# Incorporating RNA 3D Motifs Into RNA Secondary Structure Prediction

**DOI:** 10.64898/2026.12.04.771361

**Authors:** Marius Sebeke, Björn Voß

## Abstract

The function of a non-coding RNA is tightly linked to its structure, which is formed in a hierarchical folding process. During the folding process, the secondary structure forms first and provides the building blocks for the tertiary structure, which include hairpin, bulge, internal, and multi-loops. Some of these loops recur in experimentally determined tertiary structures of evolutionarily distinct RNAs. These RNA 3D motifs are characterized by non-Watson-Crick base pairs and play crucial roles in stabilizing the native RNA conformation and in facilitating protein interactions. In this work, we present RNAmotiFold, an algorithm that simultaneously predicts RNA secondary structure and detects RNA 3D loop motifs, based on motif annotations from the RNA 3D Motif Atlas. Our results show that it is competitive with other state-of-the-art approaches, in terms of both runtime and accuracy. A position-aware variant together with a partition function based probabilistic analysis makes it possible to compute individual motif occurrence probabilities. In summary, we think that RNAmotiFold significantly extends the possibilities to analyse RNA secondary structures and could serve as a valuable source of information for tertiary structure elucidation.

## Introduction

### RNA 3D motifs

In order to fulfill their functions, ncRNAs have to fold into specific three-dimensional structures. The underlying folding process is hierarchical and begins with a linear RNA that forms the secondary structure by base pairing and then folds into the tertiary structure (Michel and Westhof 1990; Brion and Westhof 1997). The secondary structure represents the pairing status of each nucleotide as either participating in a canonical cis-Watson-Crick/Watson-Crick base pair or as an unpaired nucleotide. Stacked base pairs form helices, interspersed with unpaired nucleotides that form loop regions, commonly referred to as hairpin, bulge, internal, or multiple loops. The nucleotides in the loop regions can form non-canonical base pairs that define the spatial structure of the loop (Leontis and Westhof 2001). Some of these loop arrangements have been found recurrently in the structures of unrelated RNAs (Lescoute et al. 2005). They are called RNA 3D loop motifs, henceforth referred to as RNA 3D motifs, and are characterized by their conserved three-dimensional structures (Duarte and Pyle 1998). Well-known RNA 3D motifs include the GNRA-Tetraloop, the Sarcin-Ricin motif, and Kink-Turns. RNA 3D motifs have a structure stabilizing effect and mediate intramolecular interactions, e.g. protein-RNA interactions, making them vital for the functionality of ncRNAs.

Due to their recurrent nature, RNA 3D motifs are commonly discovered *de novo* by comparative studies of RNA tertiary structures, for example, with FR3D (Sarver et al. 2008). FR3D generates local alignments of spatial structures to identify conserved substructures and is the method used to build the RNA 3D Motif Atlas (Petrov et al. 2013). For this, FR3D scans a non-redundant structure data set from the RCSB PDB (Berman et al. 2003) for recurring substructures (Petrov et al. 2013) that are subsequently clustered by structural similarity. These clusters, together with their non-canonical base pair signatures as well as the known sequence instances, form the content of the RNA 3D Motif Atlas. For the purpose of this work, we interpret RNA 3D motifs as the sequence of nucleotides in the loop regions. We are thus abstracting from their non-canonical base pair interactions and represent each motif as the set of sequences known to form the motif.

### RNA secondary structure prediction and motifs

Analyzes of RNA 3D motifs can be roughly grouped into two types: First, the identification of so far unknown motifs and new instances of known motifs by comparative structure analysis, e.g., using FR3D as described above; and second, searching for instances of known motifs in RNA sequences. Here, we focus on the second type, and there are basically two conceptually different ways to approach this problem. Because RNA 3D motifs are structural elements with specific sequence signatures, they can be handled either in a sequence-first or a structure-first approach. In a sequence-first approach, an RNA sequence is first scanned for potential RNA Motifs based on the sequence, which can be done by exact or fuzzy matching, e.g., using bayesian networks. Secondly, the candidate locations are evaluated to determine whether they are embedded in the required structural context, such as an internal or hairpin loop. Because RNA 3D motifs are often rather short, with most motifs between 3 and 15 nucleotides, a large number of matches must be evaluated, resulting in elevated computation time. This strategy is implemented in tools such as BayesPairing (Sarrazin-Gendron et al. 2019) and RMDetect (Cruz and Westhof 2011).

In the structure-first approach, a set of candidate structures is generated by suboptimal folding, e.g., with RNAsubopt (Lorenz et al. 2011), or stochastic sampling of suboptimal structures. These candidates are checked for possible motif insertion sites, i.e., loop regions that are equal to or similar to a known motif, using either exact (RNA-MoIP (Loyer and Reinharz 2024)) or fuzzy matching (RNABayesPairing2 (Sarrazin-Gendron et al. 2020)), as mentioned before for the sequence-first approach. This separation of structure prediction and motif insertion results in a sequential workflow and introduces the overhead that structural parts shared by many structures are evaluated repeatedly for each candidate structure in which they occur. Furthermore, accommodating a motif within a candidate loop may necessitate the removal of certain base pairs. RNA-MoIP , for example, uses Integer Programming to derive the motif-containing structure that maximizes a scoring scheme which combines a penalty for base pair removal and a bonus for motif matching. In general, structure-first approaches suffer from the large number of suboptimal structures and the costs to compute them, or the non-deterministic behavior of stochastic structure sampling. Another powerful method in RNA structure analysis are Covariance Models (CM) (Eddy and Durbin 1994). They rely on evolutionary information, namely co-variation of base pairing positions within multiple sequence alignments, and have been successfully used to collect RNA families, such as in the RNA families database Rfam (Griffiths-Jones et al. 2003) (Ontiveros-Palacios et al. 2025). Compared to functional RNA, RNA motifs are much shorter and lack significant structural conservation with respect to canonical base pairing. Nevertheless, CMs for some RNA motifs have been created and are part of Rfam, but to do this, large sequence contexts up- and downstream of the motifs had to be used, which may introduce biases and impact specificity (Gardner and Eldai 2015).

Covariation also forms the basic source of information for the recently introduced CaCoFold-R3D (Karan and Rivas 2025). It combines a stochastic context free grammar for RNA structure in general with specific grammars for RNA 3D motifs and, given a set of pre-aligned sequences, predicts the most probable consensus structure, including motifs. The prediction maximizes probabilities learned from aligned sequences with known structures and does not make use of a thermodynamic model explicitly. In contrast to the aforementioned approaches, it integrates secondary structure prediction and motif detection directly, rather than performing these steps sequentially. Although CaCoFold-R3D can predict structures with motifs for single sequences, it can show its full potential only for alignments of related sequences. This restricts it to evolutionarily conserved RNAs, for which reliable alignments — concerning sequence, structure, and motifs — are available.

In this work, we present RNAmotiFold, a fully deterministic algorithm for the simultaneous recognition of RNA 3D motifs with thermodynamic single sequence secondary structure prediction. RNAmotiFold is an extended minimum-free-energy folding algorithm, where motifs and their combinations serve as classes in a classified dynamic programming approach. Using classification and the rigor of dynamic programming, RNAmotiFold is able to identify every possible combination of motifs in an RNA, together with its corresponding thermodynamically optimal secondary structure. It is conceptually equal to the well-known structure abstraction algorithms RNAshapes (Giegerich et al. 2004b) and RNAHeliCes (Huang et al. 2012), except that it uses RNA 3D motifs as structure abstraction. New or user-defined motifs can be easily incorporated, making it extensible and adaptable to user needs. We provide a proof-of-concept benchmark for the efficiency of finding motifs and a benchmark comparison to state-of-the-art tools. Finally, we present probabilistic motif analysis and a position-aware variant of RNAMotiFold, which, in combination, allow the calculation of probabilities for the occurrence of a motif in the ensemble of structures.

## Results

### Motif implementation

#### Motif collection

The basis for the detection of RNA 3D motifs within RNAmotiFold are collections of sequences that represent RNA 3D Motifs. Each member of a collection represents a known sequence variant of the motif. We used the RNA 3D Motif Atlas to compile these collections. Therein, a motif is a cluster of geometrically similar structural elements (predicted by FR3D (Sarver et al. 2008)) found within RNA 3D structures from the PDB, and they are either hairpin or internal loop motifs. Some of them contain instances of well characterized RNA 3D motifs, such as the GNRA tetraloop or the Sarcin-Ricin loop. These instances are annotated as such, individually. For example, in RNA Motif Atlas version 4.8 the motif HL_34789.5 has 285 members annotated as a GNRA-Tetraloop, HL_48677.2 has one, and further ones are distributed over other motifs. We scan all motifs for instances annotated as one of the types shown in Table 1 and collect the corresponding sequence. Furthermore, we assign a single letter identifier to each motif type that is used by RNAmotiFold to represent the motif (see Table 1).

**Table 1.** RNA 3D motifs currently incorporated into RNAmotiFold with their common names, single letter abbreviations and loop types.

| Motif | Identifier | Loop type |
|---|---|---|
| GNRA-Tetraloop | G | hairpin |
| UNCG-Tetraloop | U | hairpin |
| T-Loop | T | hairpin |
| tRNA Anticodon Loop | L | hairpin |
| tRNA D-Loop | D | hairpin |
| Kink-Turn | K | internal |
| Sarcin-Ricin Motif | S | internal |
| C-Loop | C | internal |
| UAA/GAN Motif | A | internal |
| Tandem non-canonical cWW-pairs | M | internal |

#### Motif incorporation

RNAmotiFold uses minimum-free-energy minimization implemented via dynamic programming using the nearest-neighbor energy model and Turner2004 parameters (Mathews et al. 2004) for structure prediction. Lone base pairs can be handled in three ways: They can either be generally disallowed, generally allowed, or they can be allowed specifically around recognized RNA 3D Motifs. The actual motif recognition takes place in parallel to the secondary structure prediction. When potential hairpin, internal, or bulge loops are evaluated, the sequence of the unpaired region(s) is checked for an exact match to any of the sequences in RNAmotiFold’s sequence collections. In case of a match, the loop candidate is marked with the corresponding single letter identifier of the recognized motif. Identifiers for all the loops in the same candidate are concatenated to generate the “motif string”. The “motif string” retains the order of the motifs, but not their nesting or their exact position. Candidates without any motifs are represented by the ’_’ symbol. The motif string serves as a classifier that partitions the candidates into disjoint classes. Within a class, all candidates carry the same combination of motifs, including no motif. This classification is combined with (class-wise) free energy minimization, which is known as classified Dynamic Programming (cDP) (Voß 2024)^1^. In cDP, a class is represented by its optimal candidate; co-optimal or suboptimal candidates are not considered further, ensuring that computational complexity stays within reasonable limits. For each class, RNAmotiFold computes the minimum-free-energy representative structure, together with its motif string and a modified Dot-Bracket representation, which indicates motif positions by the corresponding motif identifier.

#### RNAmotiFold

RNAmotiFold does not only consider all motifs but also all possible motif combinations. As an example, the truncated 5S rRNA from *Xenopus laevis*, PDB entry 1UN6, contains a UNCG-Tetraloop, a GNRA-Tetraloop, and a Sarcin-Ricin loop (Lu et al. 2003). The prediction with RNAmotiFold shown in Fig. 1A reveals the corresponding structure as the fourth best in terms of free energy and with the motif annotation UGS. It is important to note that this is not done in a post-processing step, but is rather the direct result of the computation. The drawback to this is that the number of possible motif combinations can be large, especially for long sequences, which increases the runtime. For this reason, it is possible to limit the number of classes that are computed to the *k* best in terms of free energy. For the example Fig. 1A we used *k* = 5.

**Figure 1.**
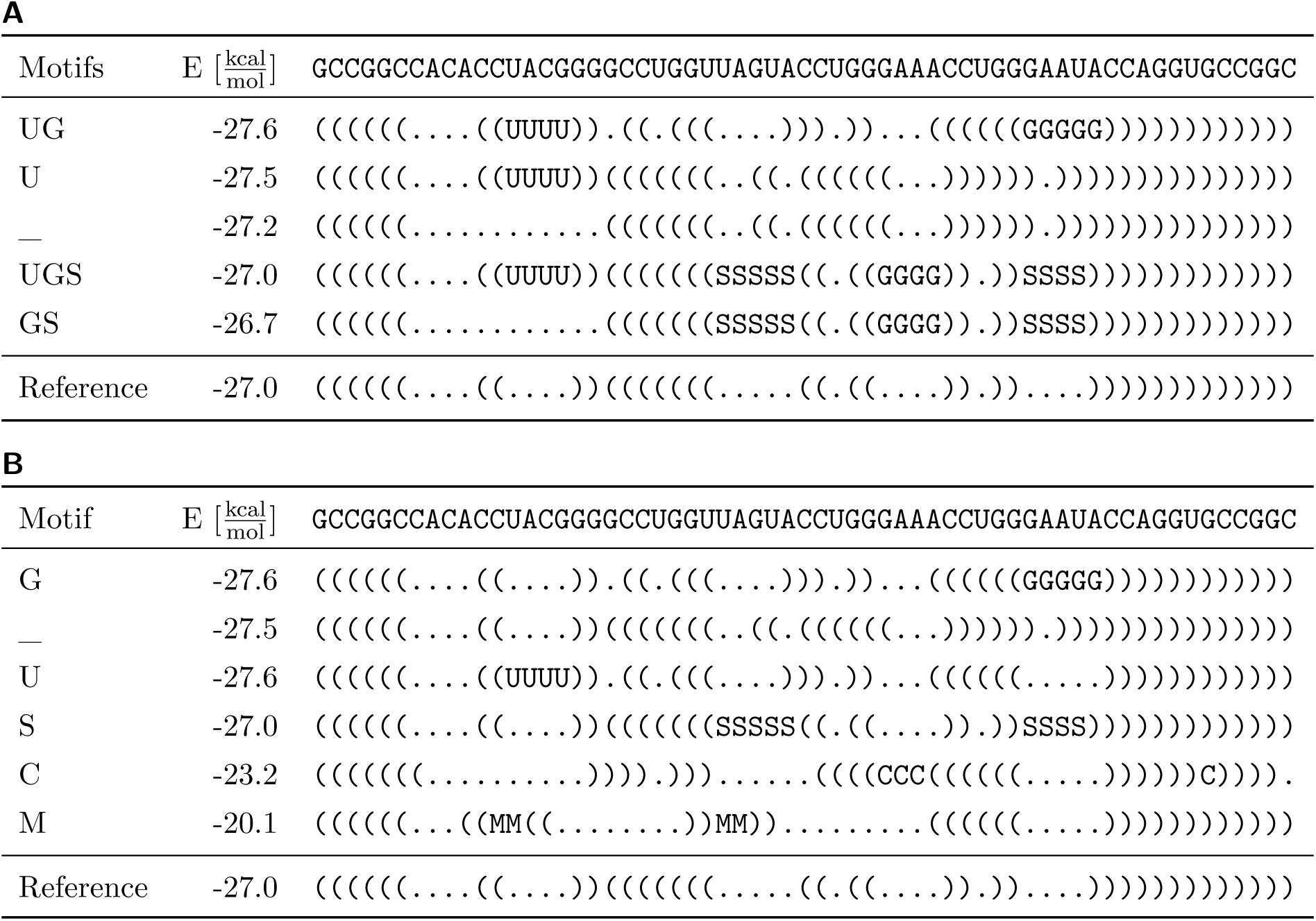
Title: RNAmotiFold predictions for truncated *Xenopus laevis* 5S rRNA (RCSB PDB ID 1UN6). Legend: RNAmotiFold predictions for a truncated 5S rRNA from *Xenopus laevis* (RCSB PDB ID: 1UN6) in (A) combinatorial mode and in (B) single-motif mode. For the combinatorial mode the five lowest free energy predictions are shown and for the single-motif mode we identified the UNCG (U) and GNRA (G) tetraloop motifs, the Sarcin-Ricin (S), all found in (a), as well as two additional motifs, the C-Loop (C) and Tandem non-canonical cWW pairs (M). The lowest-energy motif-free structure is indicated by the underscore. The reference secondary structure was determined from the corresponding 3D structure with RNApdbee (Pielesiak et al. 2026) and its free energy calculated with the RNAeval web server (Lorenz et al. 2011)

We have also implemented a single-motif mode, which avoids the combinatorial explosion of motif combinations. In this mode, RNAmotiFold runs separate predictions for each motif. Candidate structures may contain zero or more instances of the same motif. For each prediction/motif, we limit the number of classes to *k* = 2, which ensures that we predict the lowest free energy, motif-containing structure. This holds true because if the mfe structure contains the motif, it will be the best in terms of free energy. If not, the second best class must be the one with the motif, or none if the motif is not present at all.

Due to the fact that in single-motif mode the algorithm is run several times (once for each motif) on the same sequence, the results are compiled in a post-processing step. An example is shown in Fig. 1B. The C-Loop and tandem non-canonical cWW pairs in Fig. 1B are likely random hits because their free energies differ substantially from that of the minimum-free-energy structure. Both the full combinatorial and single-motif modes can be restricted to any number of specific motifs, making the algorithm highly adaptable to users needs.

#### Positional motif abstraction

The default motif-string classifier of RNAmotiFold, shown in “Motif implementation”, is ambiguous in some cases. If the same motif occurs at different positions, these instances cannot be distinguished in the absence of other motifs. A minimal example of this is shown in Fig. 2, where it is clear that another structure exists that contains only the second GNRA-Tetraloop, but not the first. This structure is missing because it would have the same motif string G as the structure in row 2.

**Figure 2.**
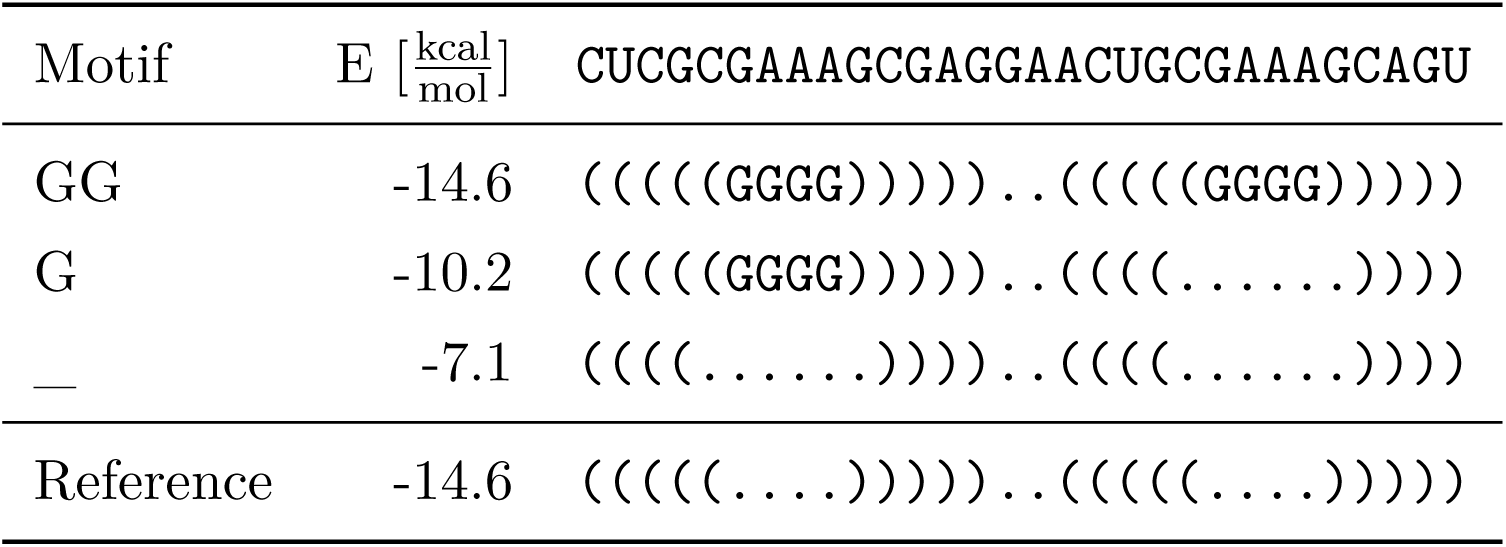
Title: Positional ambiguity in a RNAmotiFold prediction for part of the DUF-3268 K-junction (RCSB PDB ID 8ITS). Legend: Minimal example illustrating ambiguity in an RNAmotiFold prediction. The sequence used is part of the DUF-3268 K-junction, RCSB PDB ID 8ITS. The reference secondary structure was determined from the correpsonding PDB file with RNApdbee (Pielesiak et al. 2026) and its free energy was calculated with the RNAeval web server (Lorenz et al. 2011)

To differentiate instances of the same motif at different positions, we combined our motif identification with positional structure abstraction as introduced with RNAHeliCes (Huang et al. 2012). Now, each motif is represented by its identifier and the central position of the closing base pair of the motif-containing loop. We call this variant RNAmotiCes. As a result, instances of the same motif in different locations are treated as different classes, as shown in Fig. 3. RNAmotiCes provides all features of RNAmotiFold, including both prediction modes, limiting the number of computed classes, and motif selection.

**Figure 3.**
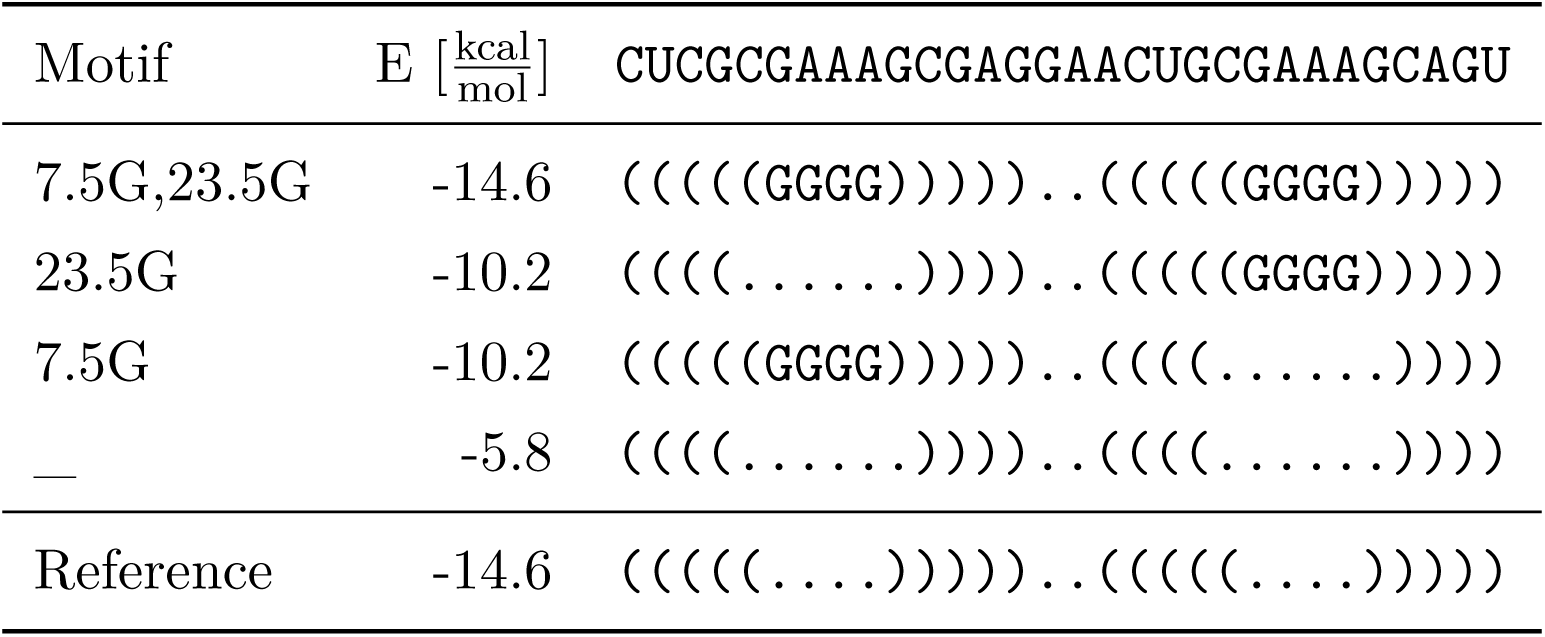
Title: RNAmotiCes distinguishes the two GNRA tetraloop locations in the DUF-3268 K-junction example (RCSB PDB ID 8ITS). Legend: Minimal example illustrating no ambiguity in RNAmotiCes predictions, which distinguishes between the GNRA-Tetraloop locations. The sequence used is part of the DUF-3268 K-junction, RCSB PDB ID 8ITS. The reference secondary structure was determined from the corresponding PDB file with RNApdbee (Pielesiak et al. 2026) and its free energy was calculated with the RNAeval web server (Lorenz et al. 2011)

### Benchmarks

#### Validation benchmark

To validate RNAmotiFold’s motif recognition, we tested it on the RNA sequences of the structures used to derive the motif sequence collections from RNA 3D Motif Atlas version 4.8. Accordingly, we gathered the full RNA sequences of each structure that contains one of the loops used to build the sequence collections of this RNA 3D Motif Atlas release. The sequences were restricted to lengths between 20 and 500 nucleotides. This resulted in a benchmark set of 550 annotated motif instances in 323 sequences. We then predicted the secondary structure of each sequence with RNAmotiFold in single-motif mode, allowing us to identify the minimum-free-energy structure that supports each motif. The predicted motif locations were extracted from the modified Dot-Bracket representations and compared with the RNA 3D Motif Atlas annotations to determine whether the correct motifs were identified at the right positions. In total, RNAmotiFold predicted 98.2% (540 of 550) of the motif instances correctly, as shown in Table 2. The ten remaining sequences were analyzed more deeply using RNAmotiCes, resulting in the detection of the ten remaining motifs. In summary, this shows that the motif recognition process, in general, is able to recover all 550 motif instances.

**Table 2.** Results for RNAmotiFold applied to sequences from the RCSB PDB. The predictions were evaluated based on how often RNAmotiFold correctly predicted the annotated motif instance, divided by the total number of instances for each motif. Predictions were performed using RNAmotiFold in single-motif mode and only the lowest free energy structure for each motif was evaluated.

| Motif | Total (*n*) | Correct (*n*) | Correct (%) |
|---|---|---|---|
| GNRA Tetraloop | 194 | 188 | 96.9 |
| UNCG Tetraloop | 43 | 43 | 100 |
| tRNA T-Loop | 135 | 133 | 98.5 |
| tRNA D-Loop | 51 | 51 | 100 |
| tRNA Anticodon Loop | 45 | 45 | 100 |
| Kink-Turn | 35 | 35 | 100 |
| Sarcin-Ricin Motif | 19 | 19 | 100 |
| C-Loop | 7 | 7 | 100 |
| UAA/GAN Motif | 3 | 3 | 100 |
| Tandem nc-cWW base pairs | 18 | 16 | 88.9 |
| Total | 550 | 540 | 98.2 |

#### Rfam benchmark

In a second benchmark, we compared RNAmotiFold to other state-of-the-art motif detection tools, namely RNAMoIP, RNABayesPairing2, and Cacofold-R3D. The benchmark was based on RMFam, a collection of motifs that is part of Rfam, and we selected those five motifs that all four tools have been reported to recognize (see Supplemental Table S1). From the Rfam database, we collected un-gapped sequences annotated with a high confidence hit for each motif, resulting in a test set of 741 sequences annotated with 744 motif instances. It is important to note that although the sequences are assigned high-confidence scores by the covariance model, there is no independent evidence for their true nature in many cases. Performance on this benchmark was measured in terms of F1-Score. Details on how predictions were evaluated are given in “Benchmarking”.

Fig. 4A shows the performance of each tool. Overall, RNAmotiFold performed best and predicted 92.18% correctly, followed by BayesPairing2 with 72.78%, Cacofold-R3D with 69.95% and RNAMoIP with 7.68%. Obviously, the benchmark set is dominated by the two Tetraloop motifs (UNCG and GNRA). A more detailed look at the individual motifs shows that RNAmotiFold performs best on the Tetraloop motifs, while BayesPairing2 has the strongest performance on T-Loops, Kink-Turns, and Sarcin-Ricin motifs. Additionally, BayesPairing2’s performance changes depending on the depth of sampling. Cacofold-R3D also achieves good results on the Tetraloop motifs but struggles with both T-Loops and Kink-Turns while failing to recognize any of the Sarcin-Ricin motifs. RNAMoIP showed the worst performance on most motifs, with the highest rate of correctly predicted motifs at 18% for Kink-Turns. Notably, using RNAmotiCes on this benchmark resulted in only marginal improvements over RNAmotiFold, as shown in Supplemental Table S2.

**Figure 4.**
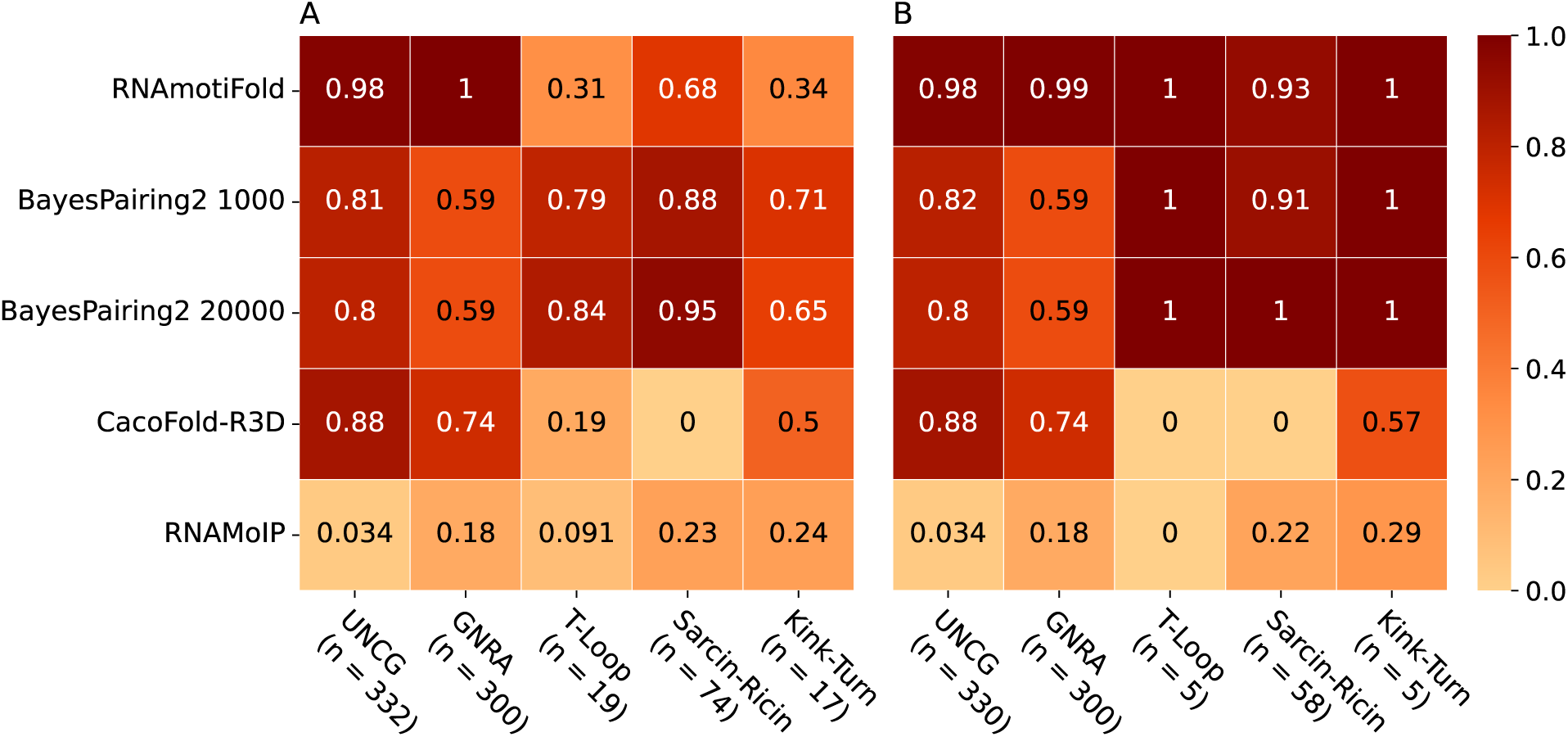
Title:Benchmark results for RNAmotiFold, BayesPairing2, Cacofold-R3D, and RNAMoIP on Rfam motif annotations. Legend: F1-Scores of RNAmotiFold, BayesPairing2, Cacofold-R3D, and RNAMoIP, on motif annotations from the Rfam database. (A) Performance of each tool on all high-confidence Rfam motif annotation for each of the motifs.(B) Performance of each tool on only the motif annotations that could be mapped to a known motif sequence, supported by a surrounding base pair. Mapping was performed by checking if any motif sequence from the RNA 3D Motif Atlas, version 4.8, was present in the annotated motif region. If a sequence was found, it was additionally required that at least one surrounding base pair could be formed.

We took a closer look at the poor performance of RNAmotiFold on T-Loop, Sarcin-Ricin, and Kink-Turn motifs. We found that many of the Rfam motifs that RNAmotiFold failed to predict are not represented by a sequence variant in the RNA 3D Motif Atlas or show a different structural context than expected, i.e., the motif is not directly embedded between canonical base pairs. As shown in Table 3, these are 19 and 25 motif cases, respectively. Interestingly, for T-Loops, sequence mapping was the major issue, while for Sarcin-Ricin motifs, the correct structural context was not always provided. For Kink-Turns, both effects contribute similarly, and the two Tetraloop motifs are affected to only a negligible degree. As mentioned before, the entries in Rfam are partly predictions based on covariance models, such that their true nature is not guaranteed.

**Table 3.** Analysis of RMfam motif entries. Sequence variants that are not found in the RNA 3D Motif Atlas are called *unmapped* and those where the annotated motif is not surrounded by valid base pairs are assigned *no structure*.

| Motif | Total | Unmapped | No structure | Remaining |
|---|---|---|---|---|
| UNCG | 332 | 0 | 2 | 330 |
| GNRA | 300 | 0 | 0 | 300 |
| T-Loop | 19 | 14 | 0 | 5 |
| Sarcin-Ricin | 74 | 0 | 16 | 58 |
| Kink-Turn | 17 | 5 | 7 | 5 |

On this curated dataset, RNAmotiFold’s performance on T-Loops, Kink-Turns, and Sarcin-Ricin motifs improves significantly. The same applies to BayesPairing2. Cacofold-R3D and RNAMoIP show only slight changes in their performance.

A deeper analysis using RNAmotiCes recovers the missing Tetraloop and Sarcin-ricin motif instances, nicely showing that the motif recognition itself works perfectly (see Supplemental Table S3).

The run times of the tools, measured in wall clock time, for the benchmark are shown in Fig. 5. RNAmotiFold in single-motif mode is the fastest, followed by RNAmotiFold in combinatorial mode, which is restricted to the *k* = 10 lowest free energy motif combinations. For sequences longer than 300 nucleotides, BayesPairing2 actually overtakes RNAmotiFold, as BayesPairing2 switches to windowing for sequences of this length.

**Figure 5.**
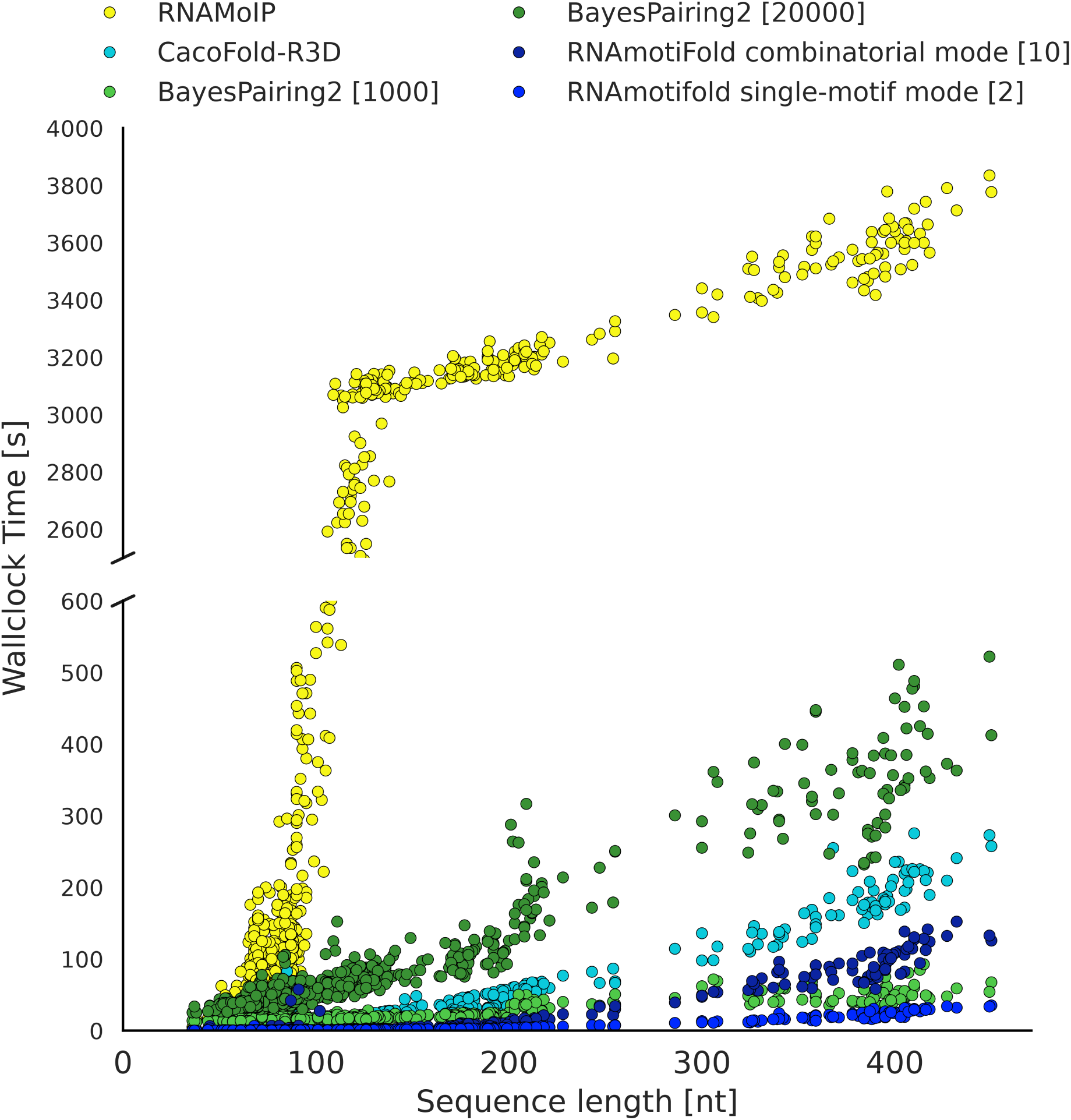
Title: Wall-clock runtime versus sequence length for the Rfam benchmark. Legend: Wallclock run time for RNAmotiFold in combinatorial mode (*k* = 10), RNAmotiFold in single-motif mode (*k* = 2), Cacofold-R3D, BayesPairing2 with a sample size of 1000, BayesPairing2 with a sample size of 20.000, and RNAMoIP on the Rfam benchmark. RNAMoIP predictions are ended prematurely by an program-internal timer if the calculations aren’t completed, which was left at the default value of 3000*s* for this benchmark.

Most of the speed advantage of the single-motif mode can be attributed to the parallel execution of the individual predictions for each motif. Supplemental Fig. S1 also provides an overview of how RNAmotiFold’s runtime behaves on the same data set when we use different values for *k* in combinatorial mode. Cacofold-R3D and BayesPairing2 show comparable performance, while RNAMoIP takes significantly longer. It is important to note that RNAMoIP was run with the default limit of 3000 seconds for the structure optimization step, which explains the behavior for sequences longer than 100 nt.

### Motif probabilities

#### Class-wise probabilities

Classified DP can be used for probabilistic analysis of the folding space of RNA based on the partition function (Voß et al. 2006). Therefore, we implemented a corresponding algorithm that computes the probability *P* for each possible motif combination *M* of the complete folding space *S*. The partition function *Q* for *S* is defined as follows:

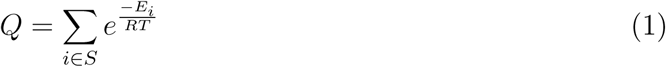

where *E_i_* represents the free energy of structure *i* in *kcal/mol*, *T* is the temperature in Kelvin, and *R* is the universal gas constant. Accordingly, the partition function value *Q_M_* for a specific motif combination *M* is:

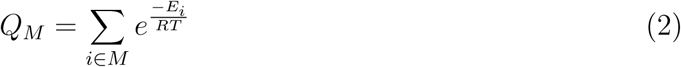

The probability *P(M)* of motif combination *M* is then

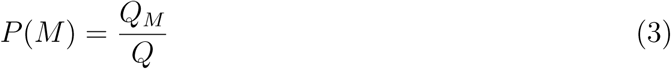

We do not need to compute *Q* explicitly because the classification is disjunct and complete, meaning every secondary structure belongs to exactly one class. As a result, we can calculate *Q* by summing the *Q_M_* values. Results of the probabilistic motif analysis for the sequence from Fig. 1 are given in Table 4. It shows that the thermodynamically most favorable motifs also dominate within the ensemble of structures. A closer look at the representative structures in Fig. 1A shows that the UNCG-Tetraloop (U) is always exactly the same, but the GNRA-Tetraloops (G) are not. The G in the ’UG’ class is at a different position than the G in the ’UGS’ and ’GS’ classes. As a result, it would be correct to sum the probabilities of all classes containing a ’U’ to calculate the total probability of the UNCG-Tetraloop, but it would be incorrect in the case of the GNRA-Tetraloops. We have already addressed this ambiguity problem above and introduced RNAmotiCes as a solution.

**Table 4.** Probabilities for motif combinations, calculated using RNAmotiFold (left) and RNAmotiCes (right) in combination with the partition function. RNAmotiCes gives a more in depth look at motifs in different position in the sequence, which comes at the cost of an increase in run time. Motif combinations with a probability below 0.005 are not shown. The sequence used is a truncated 5S rRNA from *Xenopus laevis*, RCSB PDB ID: 1UN6.

| RNAmotiFold | *P*(*M*) | RNAmotiCes | *P*(*M*) |
|---|---|---|---|
| UG | 0.3456 | 14.5U, 47G | 0.3264 |
|  |  | 14.5U, 37.5G | 0.0191 |
| U | 0.3404 | 14.5U | 0.3404 |
| _ | 0.1635 | _ | 0.1635 |
| UGS | 0.0746 | 14.5U, 37.5G, 37S | 0.0640 |
|  |  | 14.5U, 37.5G, 37.5S | 0.0105 |
| G | 0.0364 | 47G | 0.0272 |
|  |  | 37.5G | 0.0092 |
| GS | 0.0358 | 37.5G, 37S | 0.0308 |
|  |  | 37.5G, 37.5S | 0.0050 |

#### Individual motif probabilities

It is straightforward to implement a probabilistic version of RNAmotiCes, since only the classification changes. This allows us to calculate the probability of a motif occurring at a specific position. The example in Table 4 shows that the RNAmotiFold motif probabilities nicely split up into the positional variants when using RNAmotiCes. Furthermore, we can now compute probabilities of individual motifs. For example, the probabilities of the GNRA-Tetraloops at positions 47 (47G) and 37.5 (37.5G) are 0.3536 and 0.1386, respectively, and the UNCG-tetraloop at position 14.5 (14.5U) has a total probability of 0.7604.

Both RNAmotiFold and RNAmotiCes support motif probabilities in single-motif and combinatorial modes and allow users to restrict predictions to a subset of the available motifs. Because the computation time is dominated by the number of classes in the folding space, reducing the number of motifs is key to reducing runtime.

## Discussion

With RNAmotiFold and RNAmotiCes, we present two algorithms for the reliable and efficient detection of RNA 3D motifs during thermodynamic secondary structure prediction. They rely on an exact sequence matching strategy, additionally requiring the correct structural context and achieving computational efficiency by integrating this into the thermodynamic structure prediction using classified Dynamic Programming. The core of the algorithm are the motif sequence collections we collect from the RNA 3D Motif Atlas, which are grouped based on the provided annotations. By including the complete and un-gapped sequence of each loop, we try to capture all the known sequence variations for the motifs. The closing base pairs are currently not included as part of the member motif sequences to allow for more flexibility in terms of structural context. Though this may need to be reconsidered in the future, especially in cases where the closing base plays a crucial role in the structure, for example, in Kink-turns (Klein et al. 2001). There are also cases where we observe the base pair signatures of some motif instances diverging from the canonical pattern, which may warrant further refinement of our motif grouping in the future.

Overall, the exact sequence matching, in combination with our strict sequence selection process, results in a rather conservative approach, but it provides a reliable basis for future extensions and refinements. This is especially relevant because RNAmotiFold imposes no restrictions on nucleotide composition or length of motifs, not even within the same motif.

In contrast to other approaches, exact sequence matching fully sacrifices flexibility in exchange for efficiency. For future implementations, a particular area of interest is less strict matching techniques; for example, a similar approach to BayesPairing2. Its Bayesian networks, which are trained on known motif sequences and also consider their non-canonical base pairs, are used to model new motif variants. We could either use the models directly to match candidate loops or use them as generators of valid sequence variants that we include in our motif collections while keeping the exact matching strategy. In both cases, it would be very helpful to include auxiliary information, e.g., from evolutionary conservation to strengthen the analysis.

A major difference between RNAmotiFold and RNAmotiCes and other algorithms is that they incorporate all motifs at once and in parallel with thermodynamic structure prediction. This allows us to predict combinations of several motifs simultaneously and efficiently. Because this can become computationally expensive, depending mainly on the length of the sequence, we also implemented the single-motif mode, which runs separate predictions for each motif in parallel. This mode also makes it possible to query the folding space of an RNA for the existence of a specific motif while also generating information about the energetically most favorable structure supporting it. Setting the number of classes to *k* = 2 guaranties finding the most stable structure that supports the motif, if it is present and the necessary structural context (hairpin, internal, or bulge loop) exists.

Our benchmark on the RCSB PDB sequences showed that the native motif was found in nearly all cases. In the missed cases, the same motif type appeared at a different position, and the corresponding structure achieved a lower free energy. Exactly this effect is the reason for the low accuracy for tandem non-canonical cis Watson-Watson base pairs. This motif is small and lacks sequence conservation, so it can occur at many positions with almost no impact on the free energy, resulting in numerous false positives. This positional effect is taken into account by RNAmotiCes, which resolves these issues and recovers the missed cases. The comparative analysis of RNAmotiFold, BayesPairing2, Cacofold-R3D and RNAMoIP based on Rfam motif annotations showed substantial differences in their performance. Before going into the details, it is important to remind the reader that Rfam motif annotations are not all independently verified motif instances, but rather predictions with high confidence scores by covariance models (cm), built from manually curated alignments of known motif instances and surrounding sequence regions. CMs inherently allow for slight sequence and structure variations that may be invalid for a motif in nature. In order to take this into account, we additionally analyzed a confined dataset whose motif instances needed to be present in the RNA 3D Motif Atlas and be surrounded by canonical base pairs directly up- and downstream. We also want to emphasize that Cacofold-R3D is, by design, intended to identify motifs in alignments of related RNAs rather than in single sequences. The corresponding publication and the user manual state that it is applicable to single sequences; therefore, we included it in the benchmark.

All algorithms, except RNAMoIP, performed reasonably well on the Tetraloop motifs for both datasets, and BayesPairing2 also performed well on the other motifs, while RNAmotiFold had problems with T-Loops and Kink-Turns that did not appear in the confined dataset. Interestingly, BayesPairing2 also showed better performance on the confined set for T-Loops, Sarcin-Ricin loops, and Kink-Turns. This finding supports our reasoning that the Rfam motif families may contain some false positives. Comparing BayesPairing2’s results against itself, we find that in two cases prediction accuracy actually decreases when increasing the sampling depth, showing the effect of it’s non-deterministic behavior. Please note, that none of the benchmark sequences were annotated with two high confidence instances of the same motif. The poor performance of Cacofold-R3D on these motifs is mainly due to the fact that, as previously mentioned, we used Cacofold-R3D in single sequence mode, which is not optimal because it heavily relies on covariation information from multiple sequence alignments. We refer the reader to the original publication of Cacofold-R3D, which demonstrates very good performance on alignments. The overall poor performance of RNAMoIP can be mainly attributed to the fact that it uses a single structure predicted by RNAfold as the starting point. Especially for sequences longer than 150 nt, this prediction might be very different from the native, motif-carrying structure, such that the structure optimization procedure of RNAMoIP could take a long time to find it or might not find it at all. BayesPairing2, as its quasi successor, with its stochastic sampling approach, overcomes this limitation. In summary, the benchmark showed that RNAmotiFold performed best among the competitors, especially on the confined dataset. Mainly due to the exact motif sequence matching approach of RNAmotiFold. BayesPairing2 uses a probabilistic motif matching strategy, which allows for the identification of motifs whose exact sequences have not been reported before. Recently, JAR3D was used to match RMFam motifs to motif groups listed in the RNA 3D Motif Atlas (Roll and Zirbel 2026). Like BayesPairing2, JAR3D uses a stochastic approach to model RNA 3D motifs, and again, similar to BayesPairing2, JAR3D struggled the most with identifying the hairpin loop motifs from Rfam annotations.

Prediction accuracy is important, but so is the runtime. Here, RNAmotiFold was the fastest among its competitors, especially in single-motif mode. Above a sequence length of 300nt BayesPairing2 switches to windowing mode and is faster than RNAmotiFold in combinatorial mode but not in single-motif mode. The latter makes use of parallelisation and this clearly outweighs the overhead of running predictions multiple times. Furthermore, RNAmotiFold’s single-motif mode avoids the combinatorial explosion of possible motif combinations, because only multiple occurrences of the same motif result in distinct classes. It is important to emphasize that the single-motif mode corresponds to the prediction strategy used by the other tools. Noteworthy, RNAmotiFold in combinatorial mode is still comparable in speed to its competitors, though this depends on the parameter *k*. Even with *k* = 50 the runtime is comparable to that of BayesPairing2 with a sampling depth of 20000.

An absolutely new feature is the possibility of computing motif probabilities based on the partition function. Especially in the case of the position-aware variant RNAmotiCes, we can reliably estimate the probability of a single motif occurring in a distinct location within the ensemble of all possible secondary structures. In single-motif mode, we can do this with only a very slight impact on the runtime. A closer examination of the results shown in Table 4 suggests that RNAmotiCes identifies the rear GNRA-Tetraloop (47G) as the most likely candidate, in contrast to the reference structure shown in Fig. 1. This is most likely due to the structure coming from a protein-RNA complex, where the RNA is bound to a zinc-finger RNA (Lu et al. 2003). When using the full sequence, which is part of the RCSB PDB structure *7OYC*, RNAmotiCes correctly identifies the canonical GNRA-Tetraloop from the reference structure as the most likely GNRA candidate. In addition, the canonical GNRA is also the most stable GNRA-Tetraloop in the complete structure. The secondary structure prediction for the full 5S rRNA with RNAmotiFold is supplied as part of the supplemental data (Supplemental File 2, CSV). and the probabilistic analysis with RNAmotiCes can be found in Supplemental Table S4.

## Conclusion

With this work, we set out to introduce RNA 3D motifs as auxiliary information into RNA secondary structure prediction. Because of their functional importance and recurrence, RNA 3D motifs can serve as indicators for native RNA secondary structures. RNAmotiFold efficiently combines RNA 3D motif identification with secondary structure prediction by classifying secondary structures according to their RNA 3D motifs. The main challenge we still face is the construction of comprehensive sequence collections for some of the motifs. Fortunately, the growing number of RNA structures in the RCSB PDB continuously expands and refines our sequence collections. Additional sequence collections for individual motifs could also be incorporated from specialized databases. To support this, RNAmotiFold allows users to add to or replace entire motif sequence collections, making it adaptable to the users needs. On the other hand, it may be necessary to switch from our exact sequence matching strategy to a more flexible approach, e.g. using Bayesian networks or SCFGs like JAR3D. A main concern for any new system we want to use for motif detection is efficiency, because every potential loop in a RNA must be evaluated with it by RNAmotiFold. Choosing a system to identify motifs is always a tradeoff between maximizing efficiency, e.g., by comparing exact sequences like in the current version, and the flexibility of using stochastic analysis of loop sequences, with Bayesian networks or SCFGs. Considering the results of our benchmarks, there are advantages to having a more flexible motif recognition system, but especially for short hairpin loop motifs, we find that RNAmotiFold works best. Overall, we demonstrated that the native motifs are almost always in the minimum-free-energy secondary structure supporting them. This shows that classified dynamic programming provides a flexible and practical framework for incorporating RNA 3D motifs into secondary structure prediction algorithms. Furthermore, we believe that its superior run-times, while also providing a full secondary structure for each motif or motif combination, gives RNAmotiFold a significant advantage over other state-of-the-art motif detection tools. RNAmotiFold has diverse potential applications. Its speed, coupled with the ubiquity of RNA 3D motifs and the flexibility of thermodynamic secondary structure predictions, makes it ideal for high throughput contexts like transcriptomic analysis. It can be used to identify the native structure of previously unknown RNAs or to detect riboswitches in mRNAs. Finally, identified RNA 3D motifs may facilitate tertiary structure prediction by providing nucleation points for structure assembly, particularly for structurally influential motifs like the Kink-Turn.

## Materials and Methods

### Algorithm implementation

We used Bellman’s GAP (Sauthoff 2010; Sauthoff et al. 2013) to implement RNAmotiFold and its derivatives with Algebraic Dynamic Programming (ADP) (Giegerich et al. 2004a). In ADP, the search space of a combinatorial optimization problem is described by a grammar, while the scoring, pretty printing of solutions, and others are described by algebras. In the case of RNA secondary structure, the grammar defines valid secondary structures, and algebras perform free energy minimization, calculate the partition function, or produce the Dot-Bracket representation.

We based our work on the Bellman’s GAP compiler version 2024.03.11 available at https://github.com/jlab/gapc and the Fold-Grammars repository (https://github.com/jlab/fold-grammars)(Janssen et al. 2011) of algebras, grammars, and helper functions for Bellman’s GAP. In more detail, we use the Microstate grammar (gra_microstate) in the case of free energy minimization and the Macrostate grammar (gra_macrostate) for partition function based probabilistic variants. The latter is unambiguous, which is an absolute requirement for partition function computation. Further details about the grammars are given in (Janssen et al. 2011).

Both grammars disallow lone base pairs because they are usually energetically unfavorable. Nevertheless, we realized that a reasonable number of motifs in the RNA 3D Motif Atlas are closed by a single base pair. Therefore, we modified the grammars to allow for lone base pairs if and only if a motif is present in the corresponding loop. For this, we added extra productions for hairpin, internal, and bulge loops surrounded by a single base pair. Non-ambiguity is guaranteed by the production rules and semantic filtering for the existence of a motif in these loops ensures that non-motif-containing loops are excluded. Furthermore, non-ambiguity was validated by the strategy introduced in (Steffen and Giegerich 2005), showing that each structure in dotBracket notation occurs exactly once in the folding space.

In the same way as with the grammars, we reuse algebras provided by Fold-Grammars, namely algebra alg_mfe for free energy minimization and alg_pfc for partition function calculation. The actual motif recognition is implemented in the new algebra alg_motif schematically shown in Fig. 6.

**Figure 6.**
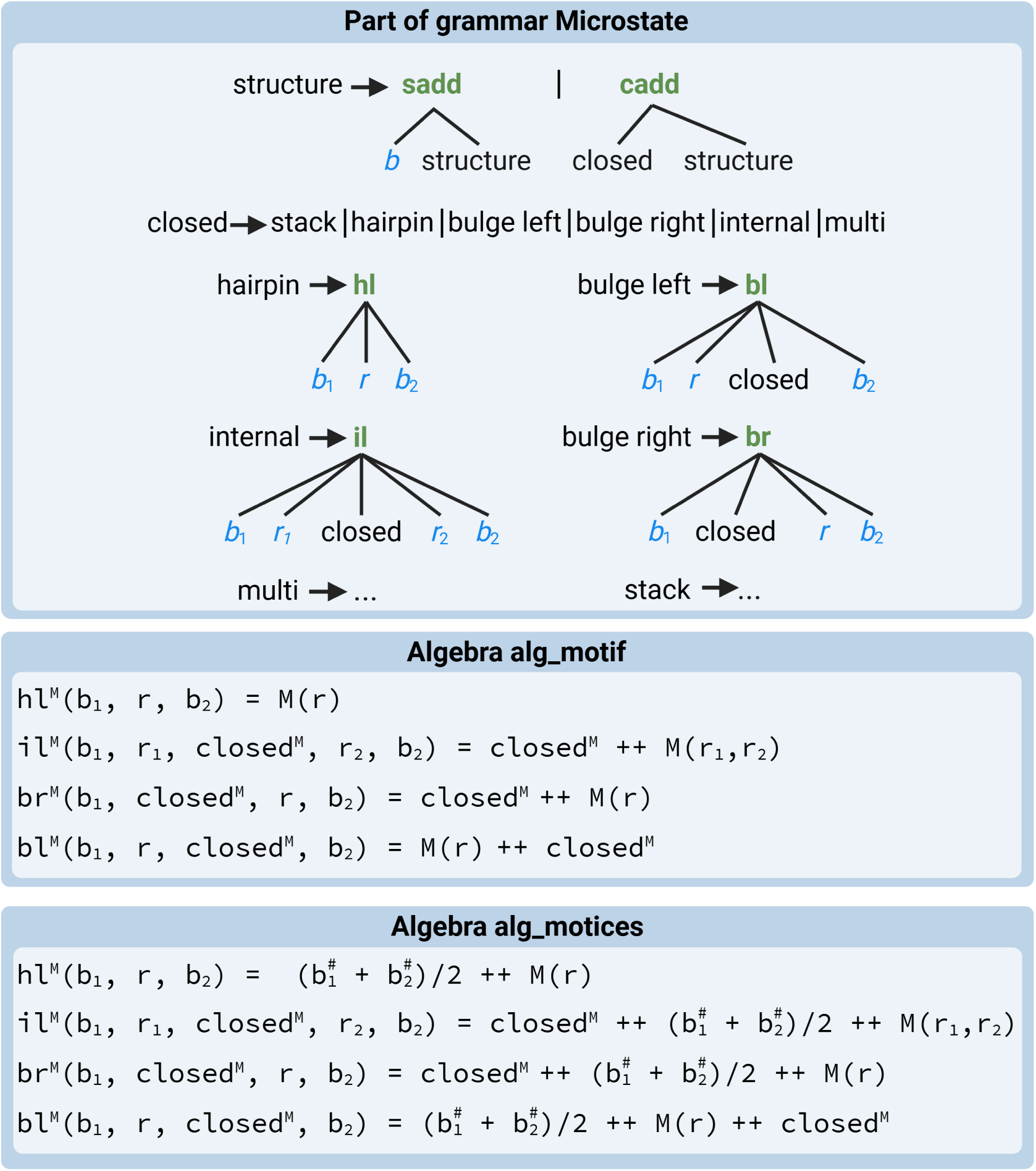
Title: Schematic representation of the essential functions for motif incorporation in Bellman’s GAP. Legend: Schematic representation of a part of the grammar Microstate for RNA folding, the motif incorporating algebra alg_motif and the position accurate algebra alg_motices. In the grammar, production alternatives from the same non-terminal are separated by vertial bars. Terminals, *b* for bases, and *r* for loop regions are given in blue. Algebra functions like sadd and hl are given in green. The central algebra functions are shown in the respective algebra panels, where *M* () represents the motif matching function and closed*^M^* is the motif string of the enclosed substructure. In the algebra functions b^#^ represents the position of a base. ’++’ denotes string concatenation.

To combine free energy minimization, motif recognition, and Dot-Bracket representation, we make use of product algebras (Steffen and Giegerich 2005), more precisely the lexicographic product (represented as *). The algebra product (alg_motif * alg_mfe) *alg_motBracket represents the basic implementation of RNAmotiFold, computing the lowest free energy candidate for each motif combination, along with its modified Dot-Bracket representation. Similarly, RNAmotiCes is based on the algebra product (alg_motices * alg_mfe)* alg_motBracket, where alg_motices extends the motif identifier with the central helix position similar to RNAHeliCes (Huang et al. 2012). The probabilistic versions are generated with the algebra products alg_motif * alg_pfc and alg_motices * alg_pfc. The python wrapper RNAmotiFold integrates all algorithms.

Finally, we also had to extend the Bellman’s GAP compiler to implement the motif matching functionality. More specifically, we extended the alphabet for the special shape type, which is an highly optimized string-like type, as well as some minor additions in terms of constructors and comparison operators for other types used in the back-end of the compiler. The fork of the modified version is available at https://github.com/RNABioInfo/gapcM.

Calculating the minimum-free-energy or the partition function value for each class yields a theoretical runtime complexity of *O*(*C* * *n*^3^), where *C* represents the number of classes (motif combinations) in the search space and *n* is the length of the input sequence. In the worst case, *C* grows exponentially with the sequence length. Restricting the computation to the *k* best classes reduces the runtime complexity to *O*(*k*\**n*^3^). Due to the fact that we allow co-optimal classes, *k* is a lower bound here; however, the actual number of co-optimal classes is usually small (in the range of *k*). Limiting the number of classes is not possible with the partition function, as all classes have to be evaluated to accumulate the correct class probabilities.

### RNA motif collection

Currently, two sets of motif sequence collections are provided: an RNA 3D Motif Atlas set and an Rfam set. The RNA 3D Motif Atlas set contains all sequences annotated with a literature supported loop motif, excluding variants marked as “related” or “mini”. Motif annotations for specific instances are provided in the downloadable annotations or json format files ( for hairpin loops: https://rna.bgsu.edu/rna3dhub/motifs/release/hl/4.8/json/ https://rna.bgsu.edu/rna3dhub/motifs/release/hl/4.8/annotations, for internal loops: https://rna.bgsu.edu/rna3dhub/motifs/release/il/4.8/annotations/ https://rna.bgsu.edu/rna3dhub/motifs/release/hl/4.8/json). To access the full loop sequences for each instance, we use the RNA 3D Motif Atlas API for pairwise interactions. Several quality checks were applied to the retrieved data to remove flawed or incomplete structures uploaded to the RCSB PDB. For example, we check if the sequence break between the two arms of an internal loop is at least five nucleotides. Hairpin loops with less than four nucleotides are excluded. Loops that contain nucleotides that cannot be converted to A, G, C, or U using the NAKB nucleotide conversion table ( https://nakb.org/modifiednt.html) are also excluded. This set is regularly updated and all versions since release 3.94 of the RNA 3D Motif Atlas are available with RNAmotiFold. The list of motifs currently included in RNAmotiFold is specified within the submodule, RNALoops, with a JSON formatted file under Misc/Applications/RNAmotiFold/motifs/motifs.json. The full sequence sets are also available as comma-separated-values files in the same directory under versions. The Rfam set was created from the multiple sequence alignments which are used by Rfam to train their motif covariance models. As this data is not regularly updated and the alignments are somewhat inconsistent, we simply noted the sequences of the unpaired regions at the locations where the motifs are annotated. This set is not influenced by the contents of the motifs.json file. Both sets can be used independently or in conjunction with each other. Users can introduce new motifs, custom sequences, or completely new sequence collections for already implemented motifs simply by providing them at runtime or updating the motifs.json to include other motifs.

### Benchmark datasets

For the RCSB PDB benchmark we gathered the full RNA sequences of all the structures contributing to the motif sequence collections of RNA 3D Motif Atlas version 4.8. Those outside the range of 20 to 500 nucleotides were filtered out, along with the sequences of motifs originating from RNA-RNA interactions. Sequences containing ambiguous nucleotides were filtered out as well. Modified nucleotides were converted to their base-nucleotide, according to the Nucleic Acid Knowledgebase nucleotide conversion table available at: https://nakb.org/modifiednt.html. If a modified nucleotide could not be converted, the sequence was removed from the test set. This resulted in a test set of 323 sequences, each annotated with one annotated motif.

The Rfam benchmark set was constructed as follows: We collected all sequences from the Rfam version 15.1, accessed on 25.04.2026, that were annotated with a high confidence motif hit, for one of the motifs available to all four tools. Hits with with an e-value at or below 0.005, were considered high confidence and the hit was included. Motif annotations, along with their e-values can be found in the motif_matches.txt file, available through the Rfam FTP archive. Only sequences in the range between 40 to 500 nucleotides were used for the benchmark. Sequences with ambiguous nucleotides were removed. This resulted in a test set of 742 motif instances in 744 sequences. It is also important to note that no sequence was annotated with the same motif twice.

### Benchmarking

All benchmarks were run on a server environment with two AMD EPYC 75F3 32-Core Processors @ 2.95 GHz, on Rocky Linux 9.6 with a total physical memory of 2048 GB.

For both benchmarks RNAmotiFold predictions were done in single-motif mode, using the sequence collections from version 4.8 of the RNA 3D Motif Atlas, Rfam Motifs were not used at all. Results were limited to the two lowest-energy classes. In the case that both of the classes contained the motif, only the structure with the lower free energy was evaluated. Lone base pairs were allowed around found motifs, otherwise lone base pairs were disallowed. An example command line call for RNAmotiFold was: RNAmotiFold.py -k 2 -f -u 2 –version 4.8 -Q 1 -b 3 -i input.fa. For the RCSB PDB Benchmark, a motif prediction was only considered correctly predicted if the motif annotated in the RNA 3D Motif Atlas was found. Manual inspection of secondary and tertiary structures was occasionally required because some RCSB PDB entries have inconsistent numbering, e.g. the GNRA Tetraloop HL_2BTE_007 from the 2BTE structure in the RCSB PDB. Otherwise the prediction was counted as incorrectly predicted. The subsequent analysis using RNAmotiCes to investigate the incorrectly predicted instances was also run in single motif mode, classifying the 50 lowest-energy classes all of which were evaluated, which was sufficient for identifying the remaining motif instances. Again, a prediction was considered correct if the motif annotated in the RNA 3D Motif Atlas was identified.

For the Rfam benchmark, RNAmotiFold was used in the same manner, utilizing the same options and parameters described for the RCSB PDB benchmark. Again, we only evaluated the lowest free energy structure for each motif. A prediction was considered a true positive if RNAmotiFold predicted the right motif within the annotated region, as specified by motif_matches.txt. The RNAmotiCes predictions were again made with the same parameters as RNAmotiFold, except that it was set to classify all possible motif locations, and they were all part of the evaluation.

RNAMoIP was used with default parameters, without supplying a secondary structure, on version 1.1.2 available at https://pypi.org/project/rnamoip/. Mappings from RNA Interaction Networks to motifs were provided by the authors in private communications and are available as part of the supplemental materials under the file name rin_motif_mapping.json. A prediction was counted as a true positive when any RNA interaction network that could be mapped to the annotated motif was inserted at any position overlapping the annotated motif region. If none of the inserted RINs that could be mapped to the motif in question were predicted in the entire sequence, it was considered a false negative. If any of the inserted RINs that could be mapped to the motif in question were predicted but not in the annotated area, it was considered a false positive.

BayesPairing2 was used through its python interface, using sample sizes of 1.000 and 20.000 and the tdma388_2025_v7 dataset. We used the commit 657a97f3 version from the tools GitLab page: https://jwgitlab.cs.mcgill.ca/sarrazin/rnabayespairing2. The BayesPairing2 module files also contain references to RNA 3D Motif Atlas IDs, which allowed us to map them to RNA 3D motifs. Only the set of modules belonging to the motifs in the benchmark was used in the predictions. For each annotated motif, the highest scoring module that could be mapped to the motif was evaluated. A prediction was considered a true positive if the highest scoring module that could be mapped to the motif was in the region annotated with the motif. If none of the modules that could be mapped to the motif were predicted in the sequence at all, it was considered a false negative. If the highest scoring module that could be mapped to the motif was predicted outside of the annotated region, it was considered a false positive.

In the case of Cacofold-R3D, the predictions were made using R-scape version 2.6.4, available on GitHub https://github.com/EddyRivasLab/R-scape, with the –cacofold –r3d options. Otherwise, default parameters were used, with only the test sequence being supplied in FASTA Format. Motif locations were taken from the generated .cacofold.helixcov files. A true positive prediction was counted when the annotated motif was predicted in the region annotated to contain the motif. If the motif was only predicted outside of the annotated region it was considered a false positive. If the motif was not predicted at all in the sequence it was considered a false negative.

For the curated benchmark shown in Fig. 4B, we checked whether any motif sequence from the RNA 3D Motif Atlas, version 4.8, was present in the annotated motif region. A matching sequence also had to support at least one surrounding base pair.

The runtime comparison in Fig. 5 used RNAmotiFold in combinatorial mode (*k* = 10) and in single-motif mode (*k* = 2), Cacofold-R3D, BayesPairing2 with sample sizes of 1,000 and 20,000, and RNAMoIP with its default internal time limit.

## Data availability

The full set of sequences collected from RNA 3D Motif Atlas version 4.8 is supplied in the supplemental data (Supplemental File 3, CSV).

Full results for all tools for the benchmarks in this article are available on FigShare at: https://doi.org/10.6084/m9.figshare.28368164. The source code is also available on GitHub https://github.com/RNABioInfo/RNAmotiFold. The RNAmotiFold version available on FigShare was used to generated all results shown in this work. The version on GitHub has since seen many changes to ease installation and optimize user experience, but it still produces the same results.

## Acknowledgments

This work was supported by the de.NBI Cloud within the German Network for Bioinformatics Infrastructure (de.NBI) and ELIXIR-DE (Forschungszentrum Jülich and W-de.NBI-001, W-de.NBI-004, W-de.NBI-008, W-de.NBI-010, W-de.NBI-013, W-de.NBI-014, W-de.NBI-016, W-de.NBI-022). The authors acknowledge support by the High Performance and Cloud Computing Group at the Zentrum für Datenverarbeitung of the University of Tübingen, the state of Baden-Württemberg through bwHPC and the German Research Foundation (DFG) for funding under “Project number 455787709” (bwForCluster BinAC 2) We also want to thank C. Adelmann for sharing his coding expertise to optimize RNAmotiFold.

## Author contributions

B.V. conceived the idea for our work, and M.S. developed the algorithm and analyzed the results. B.V. and M.S. wrote and reviewed the manuscript.

